# Larval habitats, ovitrap collections, and adult morphometrics of *Aedes aegypti* and *Aedes albopictus* in four communities of Akinyele local government area (LGA), Ibadan, Nigeria

**DOI:** 10.64898/2026.12.22.776239

**Authors:** Basirat T. Liadi-Azeez, Wasiu O. Ojifinni, Kolade T. Ibrahim, Kehinde K.O. Popoola

**Affiliations:** Department of Biology, University of Saskatchewan, Canada; Department of Zoology, University of Ibadan, Nigeria

## Abstract

*Aedes aegypti* and *Aedes albopictus* are important arbovirus vectors, yet information on their occurrence, breeding habitats and morphological variation remains limited in southwestern Nigeria. This study characterised mosquito occurrence and abundance through larval and ovitrap surveillance, examined *Aedes* species composition and sex composition of emerged adult *Aedes*, and assessed adult morphometric variation across four sites in Akinyele Local Government Area, Ibadan, Nigeria. Sampling was conducted from November 2019 to February 2020. Immature mosquitoes were reared to adults for identification and enumeration. Larval abundance was analysed using negative binomial models, while *Aedes* species composition was examined using Fisher’s exact tests. Hind-leg, wing, and proboscis measurements from 113 adult mosquitoes were evaluated using trait-specific linear models with heteroscedasticity-consistent standard errors and principal component analysis. Twenty-four containers yielded 493 larvae. Larval abundance did not differ significantly among sites (likelihood-ratio χ² = 7.66, df = 3, P = 0.054), while tyre containers had higher larval counts than plastic containers (incidence-rate ratio = 3.16, 95% CI = 1.62–6.03, P = 0.0029). A total of 342 adults emerged from larval collections and 286 from ovitraps. *Aedes aegypti* was the most abundant *Aedes* species in both collection methods. *Aedes* species composition differed among sites in ovitrap collections (P < 0.001), but not in larval collections (P = 0.425). Morphometric analyses revealed significant species and sex effects across all three traits, location effects on hind-leg and wing measurements, and a species-by-sex interaction for proboscis length. Mean temperature of the study area increased from 26.68°C in November to 29.85°C in February; rainfall declined from 106.18 mm to zero; while relative humidity also declined from 85.38% to 72.05%. These historical dry-season findings provide a baseline for local vector surveillance and support targeted source reduction, year-round mosquito monitoring, and pathogen screening to inform arbovirus surveillance in southwestern Nigeria.

## INTRODUCTION

*Aedes aegypti and Aedes albopictus* are mosquito species of major public health importance because they can transmit arboviruses, including dengue, chikungunya, yellow fever, and Zika viruses [1,2]. Their public health significance is influenced not only by their capacity to transmit pathogens but also by their ecology, behaviour, geographical distribution, and interactions with human-modified environments [1]. Although, both species exploit artificial-holding containers, they differ in aspects of habitat use and ecological adaptation, and their relative abundance can vary across geographical locations and seasons [3–5].

Studies across Nigeria have documented the occurrence of *Ae. aegypti* and *Ae. albopictus* in diverse ecological settings, including urban and peri-urban environments. Previous studies have identified artificial water-holding containers, including discarded tyres, plastic receptacles, pots, and domestic water-storage vessels, as important habitats for immature mosquito development [6,7]. These findings highlight the contribution of human-modified environments to *Aedes* breeding and the importance of container characteristics in determining larval occurrence. In Oyo State, entomological investigations have also documented the presence and distribution of *Aedes* mosquitoes, reinforcing the need for geographically targeted surveillance [7]. However, the available studies provide limited integrated information on the abundance and species composition of *Aedes* mosquitoes across different communities in Akinyele Local Government Area. In particular, the combined assessment of naturally occurring larval habitats, oviposition activity using ovitraps, and adult morphological variation has not been adequately characterized across the localities investigated in the present study. Consequently, the relationship between local breeding habitats, species composition, and morphological variation remains insufficiently understood in this area. Ibadan is a large and rapidly growing city characterized by a mix od densely populated urban neighbourhoods and semi-urban residential communities [8,9]. These areas provide different infrastructural and environmental conditions that enable availability of potential mosquito breeding habitats. Ibadan, like other cities in Nigeria, has a tropical wet and dry climate, with minimal rainfall reported between November and March, although the timing and intensity of rainfall can vary between years [10]. Reduced rainfall can decrease some temporary larval habitats, but domestic water storage and persistent artificial containers like discarded tyres can continue to support *Aedes* breeding [10,11]. These environmental characteristics make localized surveillance particularly important for identifying habitats that may sustain *Aedes* populations under different seasonal conditions.

Surveillance methods provide different but complementary information on mosquito ecology. Inspection of naturally occurring water-holding containers detect immature mosquitoes in mosquito-breeding habitat that are present at the time of sampling and can help identify container types supporting larva; development [12,13]. Ovitraps, in contrast, provide standardized artificial oviposition sites that attract gravid females and offer an indirect measure of egg-laying activity, including in areas where natural breeding habitats are hard to locate [12,14]. These two approaches therefore measure related but different aspects of mosquito ecology. Larval counts reflect the immature mosquitoes recovered from naturally occurring containers, whereas adult emergence from ovitrap-collected eggs reflects oviposition activity, subsequent egg hatching, and development under laboratory rearing conditions [12,13]. Combining these approaches provides a broader understanding of local mosquito occurrence than either method alone.

Adult morphology is another component of mosquito surveillance, and an important approach for characterizing mosquito populations. Body size and morphological characteristics can vary with species, sex, larval nutrition, crowding, and environmental conditions [15–17]. Measurements of wing, hind-leg, and proboscis lengths can help distinguish morphological patterns between species and sexes while providing information on variation among populations [18,19]. These measurements are particularly relevant in Akinyele Local Government Area, where conventional species identification alone provides limited information about morphological differences among mosquitoes collected from different locations. Furthermore, assessing several correlated morphological traits simultaneously can reveal patterns of variation that may not be apparent when individual measurements are examined independently. Principal component analysis (PCA) are therefore useful for evaluating species-, sex-, and location-associated morphological differences.

The present study examined mosquito populations from four locations in Akinyele Local Government Area, Ibadan, southwestern Nigeria: Akingbile, IITA, Ojoo, and Sasa. Specifically, the study aimed to (1) characterize the abundance and composition of adult mosquitoes obtained from larval and ovitrap collections; (2) assess variation in larval abundance among sites and container types; (3) describe site-level *Aedes* species composition and sex ratios; (4) evaluate species-, sex-, and location-dependent variation in adult morphometric traits. By integrating container-based larval surveillance, ovitrap surveillance, and adult morphometric assessment, this study provides a combined entomological baseline for Akinyele Local Government Area. The finding can help identify important container habitats for targeted source reduction, establish local patterns of *Aedes* species occurrence, and provide reference information against which future seasonal and longitudinal surveillance can be compared to guide vector-control planning.

### 3.0 Materials and Methods

### 3.1 Study Area

#### 3.1.0 Sampling Sites

Mosquito sampling was conducted from November 2019 to February 2020 at four sites — Akingbile, the International Institute of Tropical Agriculture (IITA), Ojoo, and Sasa — in Akinyele Local Government Area (LGA), Ibadan, Oyo State, southwestern Nigeria (Fig. 1). The sites were selected to represent contrasting urban and suburban characteristics within Akinyele LGA, located in the northern part of Ibadan. The study area is heterogeneous, comprising residential and commercial areas, industries, workshops and potential mosquito-breeding habitats, including discarded tyres, plastic containers, pots and other artificial water-holding receptacles [20–22].

**Figure 1.**
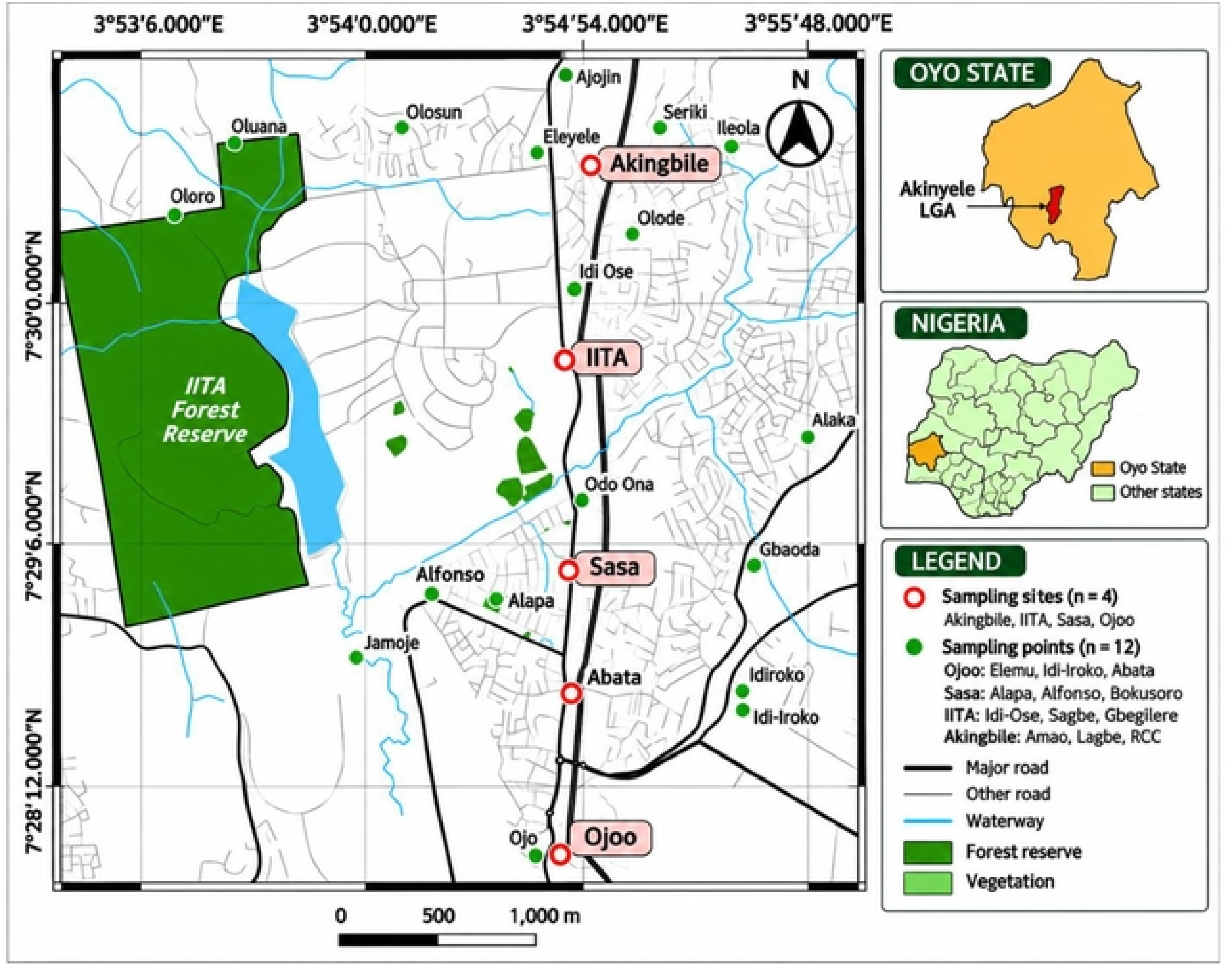
Map showing the location of the study area in Akinyele Local Government Area, Ibadan, Oyo State, Nigeria, and the four mosquito sampling sites: Akingbile, IITA, Ojoo and Sasa. (Map created in ArcGIS.)

Ojoo, towards the southern part of the LGA, is a major commercial centre characterized by shops, garages, markets, restaurants, schools and other public and commercial establishments. Sasa is another commercial centre, although it has fewer public buildings and commercial establishments than Ojoo [21]. IITA, towards the northern part of the study area, is characterized mainly by residential areas, gardens, extensive vegetation, trees and open spaces. Akingbile comprises a mixture of residential and commercial activities.

Twelve sampling points were included, with three points in each of the four sites. These were Elemu, Idi-Iroko and Abata in Ojoo; Alapa, Alfonso and Bokusoro in Sasa; Idi-Ose, Sagbe and Gbegilere in IITA; and Amao, Lagbe and RCC in Akingbile. The sampling points were selected primarily based on their geographical proximity to one another, presence of water-holding containers and potential mosquito-breeding habitats, accessibility of sampling locations for repeated weekly inspections, and adequate separation between ovitraps to reduce spatial overlap.

#### 3.1.1 Meteorological and climate data

Historical climate data covering the study period (November 1, 2019 – February 29, 2020) were obtained from gridded climate datasets. Daily mean, maximum and minimum 2-meter air temperatures were extracted from the ERA5-Land reanalysis dataset using the geographic coordinates of the four sampling sites. Daily precipitation data were obtained from the Climate Hazards Group InfraRed Precipitation with Station data (CHIRPS) version 3, using the satellite-based daily product (‘sat’). Relative humidity at 2-meter above the surface (RH2M), expressed as a percentage, was retrieved at daily resolution using the NASA POWER Application Programming Interface (API). Climate data were extracted for the study period and summarised by month to describe temperature and rainfall patterns during mosquito sampling. These datasets provide gridded historical climate estimates rather than direct observations from a meteorological station. Data were extracted in R (codes available in supplementary materials).

### 3.2 Larval Prospecting

Entomological surveys were conducted weekly to identify and characterize potential breeding habitats of immature *Aedes* mosquitoes. The study area was inspected for uncovered or incompletely covered natural and artificial water-holding containers containing stagnant water for more than three days [23]. Potential breeding habitats included discarded tyres, plastic containers, pots and other water-holding receptacles. Water containing mosquito immatures was collected from identified habitats using a scooper, spoon or plastic pipette, depending on the size and accessibility of the container. The number of scoops taken from each habitat depended on the perimeter and volume of water in the habitat [24]. Collected water samples containing larvae were transferred into labelled containers for subsequent processing and laboratory rearing.

### 3.3 Ovitrap Setup and Immature Mosquito Collection

In addition to natural larval habitat inspections, artificial ovitraps were deployed weekly across the sampling locations from mid-January to late February 2020. The ovitraps consisted of black plastic buckets with a capacity of 7 L, filled to approximately three-quarters of their volume with water. A wooden paddle was positioned diagonally against the inner wall of each bucket to provide a surface for mosquito oviposition.

Trap placement considered the presence of nearby houses and banana trees, the availability of concealed or shaded locations, and the proximity of other traps. Traps were placed approximately 100 m apart. A total of 32 ovitraps were deployed across the four sampling sites and inspected weekly.

During each inspection, mosquito larvae present in the ovitrap water were collected into smaller labelled containers. The wooden paddles were also examined for mosquito eggs. Eggs deposited on the paddles were washed into a bowl containing water and subsequently maintained at room temperature for hatching and rearing.

### 3.4 Rearing and Species Identification

Mosquito rearing, identification and morphometric procedures were conducted at the Insectary of the Entomology Unit, Department of Zoology, University of Ibadan, Nigeria. Field-collected water samples containing mosquito larvae were passed through sieves to remove debris, dirt and other unwanted materials while retaining and concentrating the larvae. The concentrated larvae were transferred into labelled containers using a plastic pipette. Larvae were visually counted and pooled according to sampling site and habitat before transportation to the laboratory for rearing.

In the laboratory, larvae were maintained in labelled containers placed inside net-screened wooden cages, at an approximate density of 50 larvae per 500 mL of water. Larvae were fed daily with powdered yeast, which was sprinkled onto the water surface for approximately 2 seconds per container. The rearing environment was at an estimated room temperature of 25–27°C under a 12:12 h light:dark photoperiod.

Relative humidity was not routinely recorded.

Following adult emergence, mosquitoes were collected daily from the cages using an aspirator [25] until emergence ceased. Emerged adults were separated according to species and transferred into newly labelled cages. They were provided with a 10% glucose solution using cotton balls soaked in the solution, which were replaced daily [26].

Adult mosquitoes were identified under a stereomicroscope using published morphological identification keys. *Aedes* species were identified using the keys and diagnostic descriptions of Edwards [27], Huang [28], Jupp [29], and Rueda [30]. *Aedes aegypti* was distinguished from *Aedes albopictus* primarily by the characteristic scutal markings: paired curved silvery-white markings forming a lyre-shaped pattern in *Ae. aegypti*, compared with a single median longitudinal silvery-white stripe in *Ae. albopictus*. Other morphological characteristics, including leg and abdominal scale patterns, were considered where necessary for species identification. *Culex*, *Anopheles*, and other culicine mosquitoes were identified using the keys of Edwards [27] and Jupp [29]. Specimens damaged during emergence or handling were excluded from morphometric assessment. Because adult mosquitoes were obtained through laboratory rearing, the numbers and sex ratios of emerged adults reflect the abundance of collected immatures, survival under laboratory conditions and emergence timing, rather than direct estimates of field adult abundance or field sex ratios.

### 3.5 Morphometry of *Aedes* Mosquitoes

A total of 113 adult *Aedes* mosquitoes, comprising 81 *Aedes aegypti* and 32 *Aedes albopictus*, were examined for morphometric variation. The specimens represented the four sampling sites: Akingbile, IITA, Ojoo and Sasa. Specimens originated from both natural larval collections and ovitrap surveillance; however, individual collection-source records were unavailable, preventing source-specific analysis.

Three morphological traits were measured for each specimen: left forewing length, entire left hind-leg length and proboscis length. To prepare specimens, wings, hindlegs and probosces were detached from the bodies. Each detached structure was positioned against an eyepiece graticule of a stereomicroscope and measured directly under the microscope. Wing length was measured as the linear distance from the axillary incision at the wing base to the distal apical margin (excluding the marginal fringe). Hind-leg length was calculated as the sum of the trochanter, femur, tibia and all tarsomeres. All measurements were recorded in millimetres (mm). The same microscope, graticule and measurement procedure were used for all specimens to ensure consistency. The graticule was not independently calibrated against a stage micrometer; so, the absolute accuracy of the measurements could not be independently verified.

### 3.6 Statistical Analysis

All statistical analyses were conducted in R statistical software. Data processing and visualization were performed using the ‘tidyverse’, ‘readxl’, ‘openxlsx’ and ‘ggplot2’ packages. Count data were analysed using negative binomial generalized linear models implemented in ‘MASS’, while estimated marginal means and pairwise comparisons were obtained using ‘emmeans’. Model diagnostics were performed using ‘DHARMa’. Morphometric analyses were conducted using ‘stats’, ‘emmeans’, ‘effectsize’ and ‘broom’. Statistical significance was evaluated at P < 0.05, with multiple-comparison adjustments applied as described below.

#### 3.6.1 Larval Abundance and Container Characteristics

Larval abundance across the four sampling sites was analysed using negative binomial generalized linear models (GLMs), with larval count as the response variable and sampling site as the explanatory variable. The site model was compared with an intercept-only model using a likelihood-ratio test. Estimated marginal means were calculated on the response scale, and pairwise site comparisons were adjusted using Tukey’s method.

The association between container type and larval abundance was examined using observations from Ojoo and Sasa, where the relevant container types were represented. A negative binomial model including container type and site as explanatory variables was compared with a site-only model using a likelihood-ratio test. Incidence rate ratios (IRRs) and 95% confidence intervals (CIs) were obtained by exponentiating model coefficients and their confidence limits. Model adequacy was evaluated using simulated residual diagnostics, including tests for dispersion and zero inflation.

#### 3.6.2 Adult Emergence and Species Composition

Adult emergence was analysed separately for larval-derived and ovitrap-derived collections. Records were standardized by sampling site, collection source, emergence date and species. Total adult emergence per collection was calculated by summing counts across recorded mosquito taxa. Negative binomial GLMs were fitted separately to larval-derived and ovitrap-derived collection totals, with sampling site as the explanatory variable. Each site model was compared with an intercept-only model using a likelihood-ratio test. Estimated marginal means were obtained on the response scale, with pairwise site comparisons adjusted using Tukey’s method.

Species composition was summarized using species-specific counts and relative proportions by sampling site and collection source. Comparisons of *Aedes aegypti* and *Aedes albopictus* composition were conducted using Fisher’s exact tests where appropriate, with pairwise comparisons adjusted using the Holm procedure. For larval-derived collections, formal comparison was restricted to Ojoo and Sasa because the other sites contributed very few *Aedes* specimens. Other site and source combinations were summarized descriptively using counts and proportions.

The sex composition of emerged *Aedes* adults was summarized by species, sampling site and collection source using male and female counts and their respective percentages. These summaries were interpreted as the sex composition of laboratory-emerged mosquitoes rather than direct estimates of field adult abundance or field sex ratios.

#### 3.6.3 Morphometric Analysis

Morphometric variation in hind-leg, forewing, and proboscis lengths was examined in relation to species, sex, and sampling location. Descriptive statistics, including means, standard deviations, medians, minimums and maximums, were calculated for each morphological trait according to species and sex, and separately by sampling location, species, and sex.

Separate linear models were fitted for hind-leg, forewing and proboscis lengths, using species, sex, sampling location, and the species-by-sex interaction as explanatory variables (Measurement = Species × Sex + Location). Type III tests were used to evaluate the effects of the explanatory variables, with heteroscedasticity-robust HC3 covariance estimation. Sum-to-zero contrasts were specified for the categorical predictors to support Type III tests.

Estimated marginal means were used to examine species differences within each sex, sex differences within each species, and pairwise differences among sampling locations. HC3-robust covariance estimates were incorporated into the estimated marginal means and contrasts. P-values for pairwise comparisons were adjusted using the Holm procedure.

Model residuals were examined using the Shapiro–Wilk test for normality and the Breusch–Pagan test for heteroscedasticity. HC3-robust inference was retained to account for potential heteroscedasticity.

Principal component analysis (PCA) was performed on the three morphometric measurements. Eigenvalues, percentage variance explained, cumulative variance, and principal-component coefficients were calculated. Individual mosquito scores and trait-loading vectors were presented together in Figure 3 to visualize multivariate patterns of morphological variation. Loading vectors were rescaled for graphical presentation only. PCA was treated as an exploratory descriptive analysis rather than a validated species-classification procedure.

## RESULTS

### 3.1 Temperature and rainfall patterns during the study period

Mean air temperature increased progressively throughout the study period, from 26.68°C in November 2019 to 29.85°C in February 2020 (Table 1). Rainfall was highest in November, with a mean monthly total of 106.18 mm across the sampling sites. Rainfall subsequently decreased considerably, with mean monthly totals of 0.22 mm in December and 2.29 mm in January, while no rainfall was recorded in February. Relative humidity varied considerably throughout the sampling period. The highest monthly mean relative humidity was recorded in November 2019 (85.38 ± 3.84%), followed by a marked decline in December 2019 (73.02 ± 6.84%). Relative humidity decreased further in January 2020, reaching the lowest monthly mean (69.22 ± 7.52%), before increasing slightly in February 2020 (72.05 ± 8.64%). Overall, mean daily relative humidity during the four-month sampling period was 74.88 ± 9.25%, with daily values ranging from 54.44% to 91.80%. Overall, the climate data indicated a transition from relatively wet conditions in November to warmer and drier conditions towards the end of the sampling period (Table 1).

**Table 1.** Monthly meteorological conditions during the Aedes mosquito sampling period in Akinyele Local Government Area, Ibadan, Nigeria.

| **Month** | **Mean temperature (°C)** | **Mean rainfall (mm)** | **Mean (±SD) Relative Humidity (%)** |
|---|---|---|---|
| November 2019 | 26.68 | 106.18 | 85.38 ± 3.84 |
| December 2019 | 27.80 | 0.22 | 73.02 ± 6.84 |
| January 2020 | 28.58 | 2.29 | 69.22 ± 7.52 |
| February 2020 | 29.85 | 0.00 | 72.05 ± 8.64 |

*Note: Temperature, rainfall, and relative humidity are averaged across the four sites.*

### 3.2 Larval Abundance and Distribution across Sampling Sites and Container Types

A total of 493 mosquito larvae were recorded from 24 sampled water-holding containers across four study sites (Table 2). Larval counts ranged from 3 to 53 larvae per container, with an overall mean of 20.54 larvae (variance = 235.56). This variance-to-mean ratio of 11.47 indicated substantial overdispersion in the larval count data, hence we ran a negative binomial regression model analysis on the data.

**Table 2.** Larval abundance and contribution by container type across sampling sites.

| **Sampling site** | **Container type** | **Habitat number (N)** | **Larvae collected (N)** | **Median larvae (IQR)** | **Contribution to total larvae (%)** |
|---|---|---|---|---|---|
| Akingbile | Tyre | 3 | 137 | 49.00 (9.00) | 27.79 |
|  | Plastic | N/A | N/A | N/A | N/A |
| IITA | Tyre | 2 | 27 | 13.50 (1.50) | 5.48 |
|  | Plastic | N/A | N/A | N/A | N/A |
| Ojoo | Tyre | 6 | 123 | 18.00 (12.00) | 24.95 |
|  | Plastic | 3 | 16 | 6.00 (1.00) | 3.25 |
| Sasa | Tyre | 8 | 173 | 19.50 (17.00) | 35.09 |
|  | Plastic | 2 | 17 | 8.50 (5.50) | 3.45 |
| **Total** |  | 24 | 493 |  | 100.00 |

IQR = interquartile range (75th percentile - 25th percentile). N/A indicates that the container type was not recorded at that site. Contribution to total larvae (%) was calculated as (larvae collected (N) in each site-container category/total larvae) \* 100.

Larval abundance varied among the four sampling sites, with the highest median count recorded at Akingbile (49 larvae per container; IQR = 9), followed by Sasa (14.5; IQR = 15.5), IITA (13.5; IQR = 15.5), and Ojoo (11; IQR = 15). A negative binomial regression model indicated that the overall effect of sampling site on larval abundance was not statistically significant (likelihood-ratio test: χ^2^ = 7.66, df = 3, P = 0.054). Model-estimated mean larval counts were 45.7 (95% CI: 22.81-91.40) at Akingbile, 13.5 (95% CI: 5.45-33.40) at IITA, 15.4 (95% CI: 10.12-23.60) at Ojoo, and 19.0 (95% CI: 12.79-28.20) at Sasa.

Tyre containers accounted for the largest contribution to larval abundance, particularly at Sasa (173 larvae; 35.09% of all larvae) and Akingbile (137 larvae; 27.7%). Container-type comparisons were restricted to Ojoo and Sasa, where both plastic and tyre containers were sampled. Only tyre containers were encountered and sampled at Akingbile and IITA. A total of 19 containers from Sasa and Ojoo were included in this analysis. This comprises of 14 tyre containers and 5 plastic containers. Median larval abundance was higher in tyre containers (18 larvae: IQR = 15) than in plastic containers (6 larvae, IQR = 2).

After accounting for sampling site, negative binomial regression showed that larval abundance was significantly higher in tyre containers than in plastic containers (Incidence Rate Ratio, IRR = 3.16, 95% CI: 1.62-6.03; likelihood-ratio test: χ^2^ = 8.85, df = 1, P = 0.0029). The model-estimated mean abundance was 20.93 larvae (95% CI: 15.44-28.40) in tyre containers compared with 6.63 larvae (95% CI: 3.71-11.90) in plastic containers. Sampling site was not a significant predictor in this model (P = 0.608).

### 3.3 Ovitrap Deployment, Retrieval, Positivity, and Immature Mosquito Recovery

A total of 32 ovitraps were deployed across the four study sites, of which 30 (93.8%) were retrieved. Eighteen retrieved ovitraps were positive, giving an overall ovitrap positivity index ((# *of positive*/# *of retrieved ovitraps*) × 100) of 60.0%. Site-specific positivity was highest in Sasa (75.0%), followed by Ojoo (62.5%), IITA (60.0%), and Akingbile (50.0%). A total of 109 egges and 351 larvae were recovered from the ovitraps. IITA recorded the highest number of larvae (136), followed by Sasa (94), Ojoo (65), and Akingbile (56). The highest egg count was also recorded in IITA (33), followed by Sasa (31), Akingbile (28), and Ojoo (17) (Table 3).

**Table 3.** Ovitrap deployment, positivity, and immature mosquito recovery across the four sampling sites.

| **Location** | **Ovitraps set** | **Ovitraps retrieved** | **Positive ovitraps** | **Eggs recovered** | **Larvae recovered** | **Ovitrap Positivity Index (%)** |
|---|---|---|---|---|---|---|
| Ojoo | 10 | 8 | 5 | 17 | 65 | 62.5 |
| Sasa | 4 | 4 | 3 | 31 | 94 | 75.0 |
| IITA | 10 | 10 | 6 | 33 | 136 | 60.0 |
| Akingbile | 8 | 8 | 4 | 28 | 56 | 50.0 |
| Total | 32 | 30 | 18 | 109 | 351 | 60.0 |

*Ovitrap positivity index (OPI) was calculated as the percentage of retrieved ovitraps containing eggs, larvae, or both: (number of positive ovitraps/number of retrieved ovitraps) \* 100.*

### 3.4 Adult Mosquito Abundance across Study Sites

A total of 628 adult mosquitoes were recorded from 83 collection events, comprising 342 adults from larval-prospecting collections and 286 from ovitrap collections. For larval-prospecting collections, the highest mean adult abundance per collection was recorded at Ojoo (13.92), followed by Sasa (8.28), Akingbile (5.00), and IITA (3.67). However, adult abundance did not differ significantly among sites (negative binomial regression: χ^2^ = 3.55, df = 3, P = 0.314). Similarly, for ovitrap collections, Akingbile had the highest mean abundance (9.67 adults per collection), followed by Ojoo (6.50), Sasa (5.63), and IITA (3.94). Differences among sites were also not statistically significant (χ^2^ = 7.40, df = 3, P = 0.060) (Table 4).

**Table 4.** Adult mosquito abundance across study sites based on larval-prospecting and ovitrap collections.

| **Collection type** | **Site** | **No. of collections** | **Total adults** | **Mean adults per collection** | **Median** |
|---|---|---|---|---|---|
| Larval Prospecting | Akingbile | 3 | 15 | 5.00 | 1.00 |
|  | IITA | 3 | 11 | 3.67 | 1.00 |
|  | Ojoo | 12 | 167 | 13.92 | 12.00 |
|  | Sasa | 18 | 149 | 8.28 | 3.50 |
|  | **Total** | **36** | **342** |  |  |
| Ovitrap | Akingbile | 9 | 87 | 9.67 | 6.00 |
|  | IITA | 16 | 63 | 3.94 | 2.00 |
|  | Ojoo | 14 | 91 | 6.50 | 5.00 |
|  | Sasa | 8 | 45 | 5.63 | 3.50 |
|  | **Total** | **47** | **286** |  |  |

### 3.5 Taxonomic Composition, Abundance and Richness of Mosquitoes across the Four Sampling Sites

Four mosquito taxa were recorded across the study sites: *Aedes aegypti*, *Ae. albopictus*, *Anopheles spp.* and *Culex spp.* In adult mosquitoes reared from larval prospecting collections, Sasa had the highest taxonomic richness, with all four taxa recorded. Akingbile and Ojoo each had two taxa, whereas only *Culex spp.* was recorded at IITA. Across the four sites, 342 adults emerged from the larval collections, comprising 242 *Ae. aegypti*, 71 *Ae. albopictus*, 17 *Anopheles spp.* and 12 *Culex spp.* (Table 5).

**Table 5.**
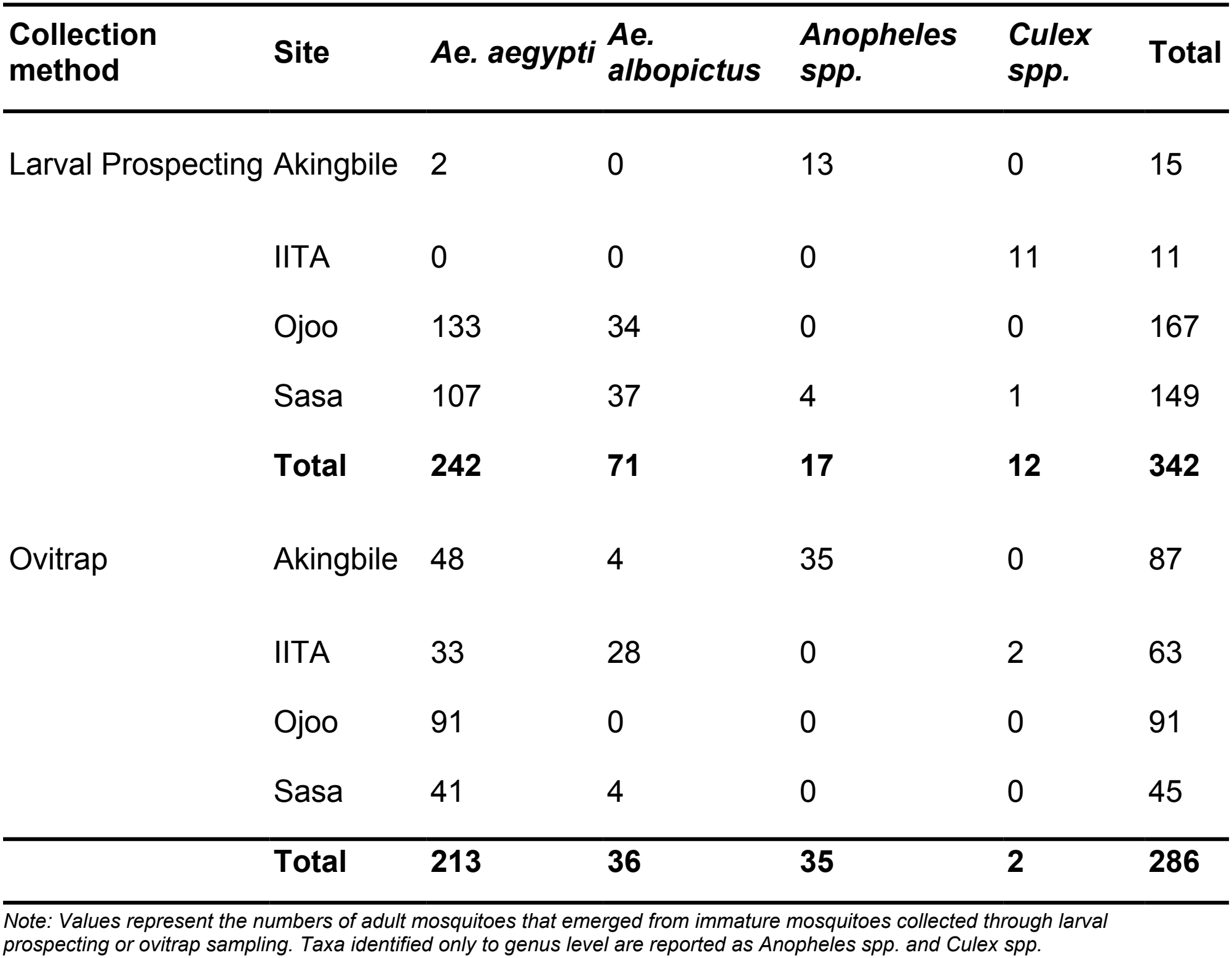
Abundance of adult mosquitoes belonging to different taxa across the four sampling sites, according to collection method.

For ovitrap collections, Akingbile and IITA each recorded three taxa, Sasa recorded two taxa, and Ojoo recorded only one taxon. A total of 286 adults emerged from the ovitrap collections, comprising 213 *Ae. aegypti*, 36 *Ae. albopictus*, 35 *Anopheles spp.* and two *Culex spp.* The site-specific abundance and distribution of each taxon are presented in Table 5.

### 3.6 *Aedes* Species Composition and Relative Abundance

A total of 313 *Aedes* adults were recorded from larval-derived collections, comprising of 242 (77.3%) *Aedes aegypti* and 71 (22.7%) *Aedes albopictus* (Table 6). The abundance ratio of *Ae. aegypti* to *Ae. albopictus* was approximately 3.4:1. Fisher’s exact test did not detect a significant difference in *Aedes* species composition among sites (P = 0.425).

**Table 6.**
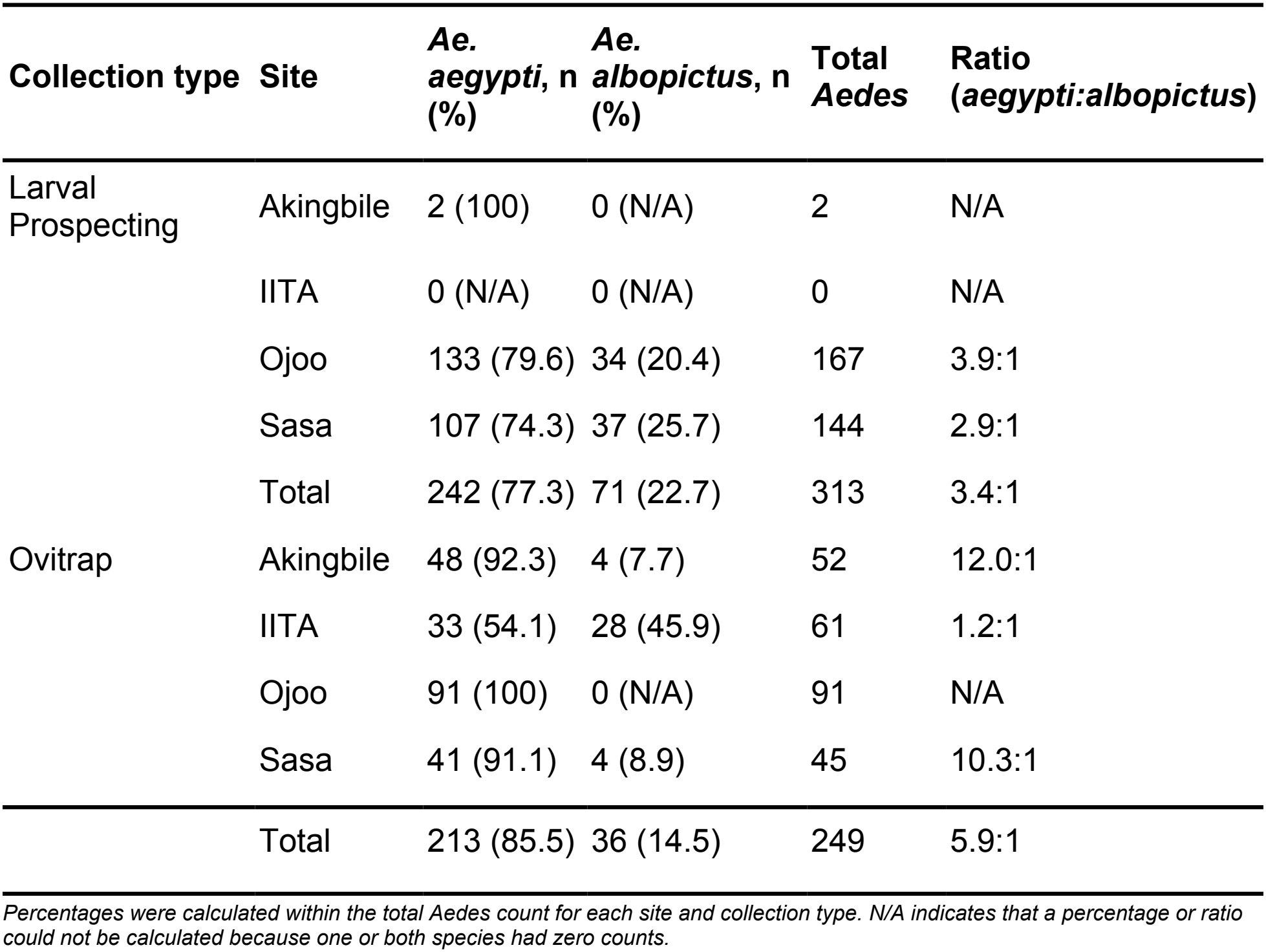
Abundance and relative composition of *Aedes aegypti* and *Aedes albopictus* across the four study sites.

Ovitrap collections yielded 249 *Aedes* adults, of which 213 (85.5%) were *Ae. aegypti* and 36 (14.5%) were *Ae. albopictus* (Table 6). Overall, *Ae. aegypti* was approximately six times more abundant than *Ae. albopictus*, suggesting *Ae. aegypti* as the dominant species in these collections. Species composition differed significantly among sites (Fisher’s exact test, P < 0.001). *Ae. aegypti* was more abundant than *Ae. albopictus* at all fur sites, but the difference was particularly clear at Ojoo, where no *Ae. albopictus* was collected. In contrast, IITA had the highest relative abundance of *Ae. albopictus*, with 28 *Ae. albopictus* compared with 33 *Ae. aegypti*. Pairwise comparisons showed significant differences between Akingbile and IITA (P < 0.0001), Akingbile and Ojoo (P = 0.0328), IITA and Ojoo (P < 0.0001), IITA and Sasa (P < 0.0001), and Ojoo and Sasa (P = 0.0328). There was no significant difference found between Akingbile and Sasa (P = 1.000).

### 3.7 Sex Ratio of Aedes aegypti and Ae. albopictus

We also examined the sex distribution of the two *Aedes* species in larval-prospecting and ovitrap collections. The analysis used exact binomial tests to determine whether the proportion of females differed from 50%.

The sex distribution of *Ae. aegypti* and *Ae. albopictus* varied between collection methods. In larval prospecting collections, females accounted for 57.9% of *Ae. aegypti* (140 females, 102 males), whereas males were slightly more numerous than females in *Ae. albopictus* (54.9%; 39 males and 32 females). In ovitrap collections, *Ae. aegypti* showed slightly higher proportion of males (53.1%, 113 males and 100 females), while *Ae. albopictus* had a higher proportion of females (69.4%; 25 females and 11 males). None of these observed ratios differed significantly from the expected 1:1 ratio after Holm adjustment (all adjusted P-values > 0.05). Thus, although some collection groups showed numerical differences between male and female counts, there was no statistically significant evidence of a departure from an equal sex ratio.

### 3.8 Morphometric Variation of *Aedes* Hind-Legs, Wings, and Probosces

A total of 113 adult mosquitoes were included in the morphometric analysis, comprising 81 *Aedes aegypti* (44 females and 37 males) and 32 *Aedes albopictus* (18 females and 14 males). The distribution of specimens across sampling locations, species and sexes is provided in Supplementary Table S1. Morphometric measurements varied with species, sex and, for some traits, sampling location (Tables 7-9). Descriptive statistics for the three morphometric measurements across species, sexes and sampling locations are presented in Supplementary Table S2.

**Table 7:** HC3-robust Type III tests of effects on morphometric measurements.

| **Trait (Length)** | **Effect** | **df** | **F** | **P-value** |
|---|---|---|---|---|
| Hind-leg | Species | 1, 106 | 116.68 | <0.001 |
| Hind-leg | Sex | 1, 106 | 22.12 | <0.001 |
| Hind-leg | Location | 3, 106 | 3.45 | 0.019 |
| Hind-leg | Species × sex | 1, 106 | 0.13 | 0.718 |
| Wing | Species | 1, 106 | 16.84 | <0.001 |
| Wing | Sex | 1, 106 | 366.77 | <0.001 |
| Wing | Location | 3, 106 | 3.95 | 0.010 |
| Wing | Species × sex | 1, 106 | 3.12 | 0.080 |
| Proboscis | Species | 1, 106 | 67.27 | <0.001 |
| Proboscis | Sex | 1, 106 | 25.07 | <0.001 |
| Proboscis | Location | 3, 106 | 0.60 | 0.617 |
| Proboscis | Species × sex | 1, 106 | 14.90 | <0.001 |

Note: *Separate linear models were fitted for each trait. HC3 heteroscedasticity-robust covariance estimates were used for Type III tests. The species × sex interaction was included in each model.*

**Table 8:** Species comparisons within sex for each morphometric trait.

| **Trait (Length)** | **Sex** | **Mean difference (mm)†** | **SE** | **95% CI** | **t** | **Adjusted P** |
|---|---|---|---|---|---|---|
| Hind-leg | Female | 0.560 | 0.078 | 0.405 to 0.714 | 7.17 | <0.001 |
| Hind-leg | Male | 0.526 | 0.058 | 0.412 to 0.640 | 9.12 | <0.001 |
| Wing | Female | 0.101 | 0.055 | -0.007 to 0.210 | 1.85 | 0.067 |
| Wing | Male | 0.232 | 0.055 | 0.123 to 0.341 | 4.21 | <0.001 |
| Proboscis | Female | 0.149 | 0.042 | 0.065 to 0.233 | 3.50 | <0.001 |
| Proboscis | Male | 0.370 | 0.043 | 0.285 to 0.455 | 8.63 | <0.001 |

Note: *†Contrast: Aedes aegypti minus Aedes albopictus. Positive values indicate a greater estimated mean in Aedes aegypti. Model-based estimated marginal mean contrasts use HC3 covariance estimates; P-values are Holm-adjusted.*

**Table 9.** Sex comparisons within species for each morphometric trait.

| **Trait (Length)** | **Sex** | **Mean difference (mm)** | **SE** | **95% CI** | **t** | **Adjusted P** |
|---|---|---|---|---|---|---|
| Hind-leg | *Ae. aegypti* | 0.224 | 0.073 | 0.080 to 0.369 | 3.07 | 0.003 |
| Hind-leg | *Ae. albopictus* | 0.190 | 0.054 | 0.083 to 0.298 | 3.52 | <0.001 |
| Wing | *Ae. aegypti* | 0.656 | 0.041 | 0.574 to 0.737 | 15.93 | <0.001 |
| Wing | *Ae. albopictus* | 0.786 | 0.062 | 0.663 to 0.910 | 12.63 | <0.001 |
| Proboscis | *Ae. aegypti* | -0.255 | 0.025 | -0.303 to -0.206 | -10.38 | <0.001 |
| Proboscis | *Ae. albopictus* | -0.034 | 0.052 | -0.137 to 0.069 | -0.65 | 0.520 |

Note: *Contrast: female minus male. Positive values indicate a greater estimated mean in females; negative values indicate a greater estimated mean in males. P-values are Holm-adjusted.*

HC3-robust Type III tests revealed significant species effects on hind-leg length (F₁,₁₀₆ = 116.68, P < 0.001), wing length (F₁,₁₀₆ = 16.84, P < 0.001) and proboscis length (F₁,₁₀₆ = 67.27, P < 0.001). Sex also had significant effects on all three measurements: hind-leg length (F₁,₁₀₆ = 22.12, P < 0.001), wing length (F₁,₁₀₆ = 366.77, P < 0.001) and proboscis length (F₁,₁₀₆ = 25.07, P < 0.001). Sampling location significantly affected hind-leg length (F₃,₁₀₆ = 3.45, P = 0.019) and wing length (F₃,₁₀₆ = 3.95, P = 0.010), but not proboscis length (F₃,₁₀₆ = 0.60, P = 0.617). A significant species-by-sex interaction was detected for proboscis length (F₁,₁₀₆ = 14.90, P < 0.001), whereas the interaction was not significant for hind-leg length (F₁,₁₀₆ = 0.13, P = 0.718) or wing length (F₁,₁₀₆ = 3.12, P = 0.080) (Table 7).

Model-based comparisons showed that *Ae. aegypti* had significantly longer hind legs than *Ae. albopictus* in females (estimated difference = 0.560 mm, 95% CI: 0.405–0.714, adjusted P < 0.001) and males (0.526 mm, 95% CI: 0.412–0.640, adjusted P < 0.001). Wing length did not differ significantly between females of the two species (estimated difference = 0.101 mm, 95% CI: −0.007–0.210, adjusted P = 0.067). However, male *Ae. aegypti* had significantly longer wings than male *Ae. albopictus* (0.232 mm, 95% CI: 0.123–0.341, adjusted P < 0.001). Proboscis length was also significantly greater in *Ae. aegypti* than in *Ae. albopictus* in both females (0.149 mm, 95% CI: 0.065–0.233, adjusted P < 0.001) and males (0.370 mm, 95% CI: 0.285–0.455, adjusted P < 0.001) (Fig. 2; Table 8).

**Figure 2.**
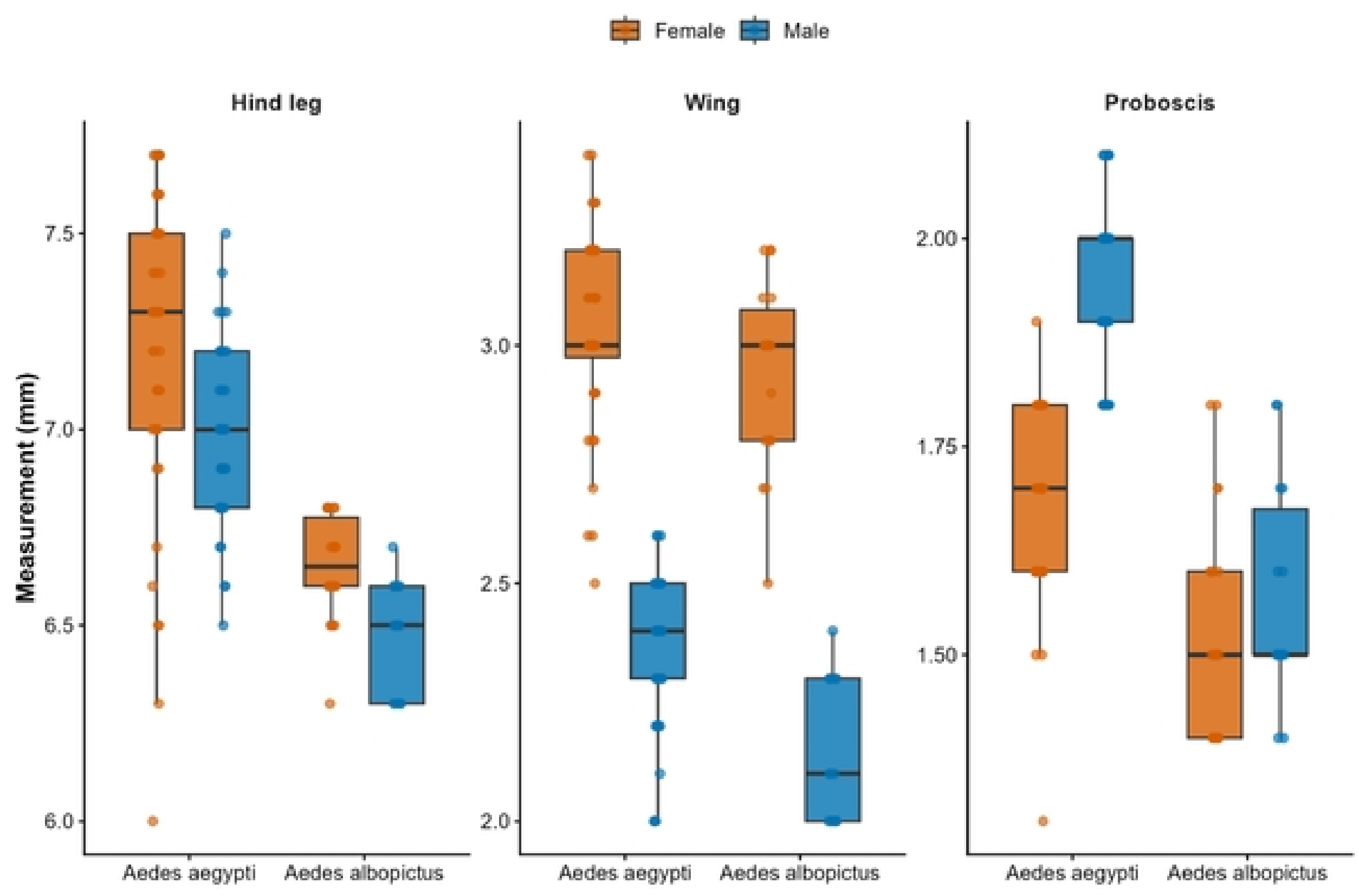
Distribution of hind-leg, wing, and proboscis measurements (mm) in female and male *Aedes aegypti* and *Aedes albopictus*. Boxplots show the median (horizontal line), interquartile range (box), and whiskers indicating the spread of the data. Individual points represent measurements from individual mosquitoes. Sample sizes were 44 female and 37 male *Aedes aegypti*, and 18 female and 14 male *Aedes albopictus* (total *n* = 113)

Females had significantly longer hind legs than males in both *Ae. aegypti* (estimated difference = 0.224 mm, 95% CI: 0.080–0.369, adjusted P = 0.003) and *Ae. albopictus* (0.190 mm, 95% CI: 0.083–0.298, adjusted P < 0.001). Female wing length was significantly greater than male wing length in *Ae. aegypti* (estimated difference = 0.656 mm, 95% CI: 0.574–0.737, adjusted P < 0.001) and *Ae. albopictus* (0.786 mm, 95% CI: 0.663–0.910, adjusted P < 0.001). In contrast, female *Ae. aegypti* had significantly shorter proboscises than males (estimated difference = −0.255 mm, 95% CI: −0.303 to −0.206, adjusted P < 0.001). Proboscis length did not differ significantly between female and male *Ae. albopictus* (−0.034 mm, 95% CI: −0.137–0.069, adjusted P = 0.520) (Table 9).

Pairwise comparisons of estimated marginal means showed that hind-leg length was significantly greater at Akingbile than at Ojoo (estimated difference = 0.221 mm, 95% CI: 0.025–0.417, adjusted P = 0.018). For wing length, the estimated mean was significantly greater at Ojoo than at IITA (IITA minus Ojoo = −0.156 mm, 95% CI: −0.285 to −0.026, adjusted P = 0.010). No other pairwise location comparisons were statistically significant after adjustment. No significant pairwise differences among locations were detected for proboscis length (Table 10).

**Table 10.** Pairwise comparisons of estimated morphometric means among sampling locations.

| **Trait (Length)** | **Location contrast** | **Mean difference (mm)** | **SE** | **95% CI** | **t** | **Adjusted P** |
|---|---|---|---|---|---|---|
| Hind-leg | Akingbile - IITA | 0.115 | 0.072 | -0.077 to 0.307 | 1.61 | 0.445 |
| Hind-leg | Akingbile - Ojoo | 0.221 | 0.073 | 0.025 to 0.417 | 3.04 | 0.018 |
| Hind-leg | Akingbile - Sasa | 0.028 | 0.071 | -0.164 to 0.220 | 0.40 | 0.693 |
| Hind-leg | IITA - Ojoo | 0.106 | 0.081 | -0.111 to 0.324 | 1.31 | 0.575 |
| Hind-leg | IITA - Sasa | -0.087 | 0.080 | -0.301 to 0.128 | -1.09 | 0.575 |
| Hind-leg | Ojoo - Sasa | -0.193 | 0.082 | -0.412 to 0.026 | -2.37 | 0.099 |
| Wing | Akingbile - IITA | 0.093 | 0.048 | -0.037 to 0.224 | 1.93 | 0.226 |
| Wing | Akingbile - Ojoo | -0.062 | 0.039 | -0.166 to 0.042 | -1.61 | 0.333 |
| Wing | Akingbile - Sasa | -0.052 | 0.053 | -0.194 to 0.089 | -1.00 | 0.643 |
| Wing | IITA - Ojoo | -0.156 | 0.048 | -0.285 to -0.026 | -3.23 | 0.010 |
| Wing | IITA - Sasa | -0.146 | 0.057 | -0.299 to 0.007 | -2.56 | 0.060 |
| Wing | Ojoo - Sasa | 0.010 | 0.052 | -0.130 to 0.149 | 0.19 | 0.853 |
| Proboscis | Akingbile - IITA | 0.011 | 0.029 | -0.068 to 0.090 | 0.37 | 1.000 |
| Proboscis | Akingbile - Ojoo | -0.028 | 0.026 | -0.098 to 0.043 | -1.07 | 1.000 |
| Proboscis | Akingbile - Sasa | -0.004 | 0.035 | -0.098 to 0.090 | -0.12 | 1.000 |
| Proboscis | IITA - Ojoo | -0.039 | 0.032 | -0.126 to 0.048 | -1.20 | 1.000 |
| Proboscis | IITA - Sasa | -0.015 | 0.041 | -0.125 to 0.096 | -0.36 | 1.000 |
| Proboscis | Ojoo - Sasa | 0.024 | 0.034 | -0.068 to 0.116 | 0.70 | 1.000 |

*Note. Contrast: first location minus second location. Estimates are adjusted for species and sex in the fitted models. P-values are Holm-adjusted.*

Model diagnostic results, including tests of residual normality and heteroscedasticity, are provided in Supplementary Table S3.

PCA of the standardized hind-leg, wing and proboscis measurements showed that the first two principal components explained 90.71% of the total variation. PC1 accounted for 49.30% of the variance and was positively associated with hind-leg length (coefficient = 0.756) and wing length (0.617). PC2 explained 41.41% of the variance and was primarily associated with proboscis length (0.831), with a negative coefficient for wing length (−0.523). PC3 accounted for the remaining 9.29% of the variance. Thus, most of the variation in the three measured morphological traits was represented by the first two principal components (Fig. 3; Tables 11 and 12).

**Figure 3.**
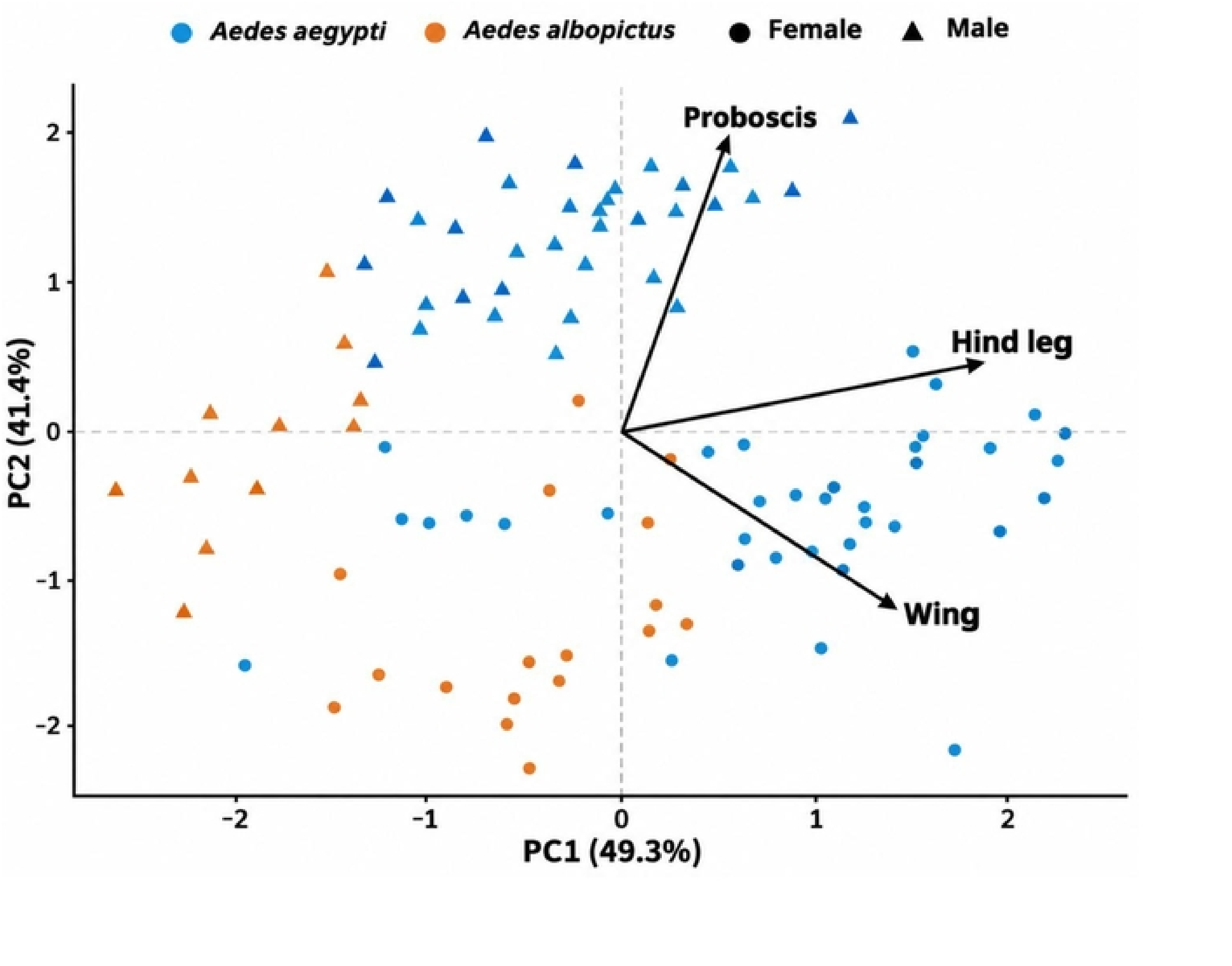
Principal component analysis (PCA) of hind-leg, wing, and proboscis measurements (mm) in *Aedes aegypti* and *Aedes albopictus*. Each point represents an individual mosquito, with circles representing females and triangles representing males. Arrows represent the loading vectors of the three morphometric measurements, indicating their contributions and directions of association with the principal components. PC1 and PC2 explain the percentages of total morphometric variation indicated on the respective axes. Loading vectors were rescaled for visual presentation alongside individual PCA scores.

**Table 11.** Eigenvalues and variance explained by principal components.

| **Principal component** | **Eigenvalue** | **Variance explained (%)** | **Cumulative variance (%)** |
|---|---|---|---|
| PC1 | 1.479 | 49.30 | 49.30 |
| PC2 | 1.242 | 41.41 | 90.71 |
| PC3 | 0.279 | 9.29 | 100.00 |

*Note. PCA was performed on centred and scaled hind-leg, wing and proboscis measurements*

**Table 12.** Principal component coefficients for morphometric measurements.

| **Measurement** | **PC1** | **PC2** | **PC3** |
|---|---|---|---|
| Hind leg | 0.756 | 0.189 | -0.626 |
| Wing | 0.617 | -0.523 | 0.587 |
| Proboscis | 0.217 | 0.831 | 0.513 |

*Note. Values are eigenvector coefficients from PCA of centred and scaled measurements.*
.

## DISCUSSION

This study investigated *Aedes* larval habitats, ovitrap collections and adult morphometric variation in four communities of Akinyele Local Government Area, Ibadan, Nigeria. Three major findings emerged. First, discarded tyres supported significantly greater larval abundance than plastic containers. Second, although *Ae. aegypti* predominated overall, the relatively high representation of *Ae. albopictus* in ovitrap collections at IITA indicated spatial variation in species composition. Third, adult morphometric characteristics differed between species and sexes, with some traits also showing variation among sampling locations. Collectively, these findings provide insights into the ecological distribution of the two *Aedes* species and demonstrate the value of combining different surveillance approaches to understand their occurrence and population characteristics.

The greater larval abundance recorded in discarded tyres is consistent with previous studies identifying tyres as important breeding habitats for *Aedes* mosquitoes in Africa. A 2022 study reported substantial *Ae. aegypti* pupal production in tyres in Ouagadougou, Burkina Faso [31]. Similarly, studies in southern Cameroon and southeastern Benin identified used tyres as frequently infested habitats [32,33]. An Africa-wide review by Oxborough also identified tyres among the commonly reported productive container types [5]. The agreement across these studies suggests that discarded tyres represent important breeding habitats for container-breeding *Aedes* mosquitoes in different ecological settings. The observed difference may be related to the physical characteristics of tyres, which can retain water and provide relatively shaded and protected conditions for larval development. Such characteristics could favour mosquito oviposition and larval survival. However, water persistence, container temperature, organic matter and larval competition were not directly assessed in the present study. Their contribution to the higher larval abundance in tyres therefore remains a plausible ecological explanation rather than a demonstrated mechanism. Nevertheless, the consistency of the present findings with previous African studies highlights the importance of considering discarded tyres in local mosquito surveillance and source-reduction programmes.

With respect to species distribution, the predominance of *Ae. aegypti* agrees with previous reports of its widespread occurrence in domestic and peri-domestic environments in tropical Africa [4]. However, the relatively high representation of *Ae. albopictus* in ovitrap collections at IITA indicates that the distribution of the two species was not uniform across the study locations. This observation contrasts with reports of stronger *Ae. aegypti* dominance in some Nigerian settings, a previous study in Enugu documented the predominance of *Ae. Albopictus* [34]. These differences suggest that the relative occurrence of the two species may vary according to local ecological conditions and sampling locations. One possible explanation for the relatively high representation of *Ae. albopictus* at IITA is variation in vegetation and habitat characteristics. Previous studies have associated this species with shaded and vegetated environments [35,36]. Differences in vegetation cover and microclimatic conditions may therefore partly account for the observed pattern. However, these environmental factors were not directly measured in this study, and their influence on species distribution cannot be established from the available evidence.

An additional consideration is the difference between the two surveillance methods. Larval surveys identify mosquitoes developing in accessible water-holding containers, whereas ovitraps provide an indication of the oviposition activity of gravid females. Previous studies have demonstrated that ovitraps can detect *Aedes* activity that may not be adequately represented by conventional larval surveys [37,38]. The detection of *Ae. albopictus* in Ojoo larval collections but not in its ovitrap collections further illustrates the differences in detection associated with these methods. Thus, the observed variation should be interpreted in relation to the sampling approach rather than as definitive evidence of species absence. Combining both methods may provide a more comprehensive assessment of local *Aedes* occurrence.

The morphometric findings provide another perspective on variation within the sampled populations. Differences between species and sexes are broadly consistent with previous studies demonstrating morphological variation in *Aedes* mosquitoes. Previous studies showed that larval nutrition and population density influence adult body size in *Ae. aegypti* [39], and also reported associations between nutritional conditions and adult morphological characteristics [40,41]. In the present study, the variation in morphometric traits across species, sexes and locations suggests that adult morphology may reflect several interacting biological and environmental influences. In particular, the species-by-sex interaction observed for proboscis length indicates that sexual differences in this characteristic may vary between the two species. Differences in larval food availability, density and water quality could potentially contribute to the observed variation. However, these factors were not experimentally investigated, and the relative contributions of environmental and genetic influences cannot be determined. Accordingly, the principal component analysis provides a descriptive assessment of morphological variation rather than evidence of genetic differentiation among populations.

An important strength of this study is its integration of larval habitat surveys, ovitrap collections and adult morphometric assessments. This complementary approach provides a broader understanding of local *Aedes* ecology than reliance on a single surveillance method. Species-level identification and the examination of 113 adult specimens also provide useful baseline information on species and sex-related morphological variation. Furthermore, the application of statistical modelling, including HC3 robust standard errors, strengthens the assessment of associations while accounting for potential heteroscedasticity.

Nevertheless, some limitations should be considered when interpreting the findings. The relatively small number of sampled containers (n = 24), together with their uneven distribution across the four communities, limits the precision of comparisons among locations. In particular, the estimate for Akingbile was based on only three containers. Therefore, the absence of a statistically significant difference among locations should not be interpreted as evidence of equivalent larval abundance. Similarly, the tyre–plastic comparison was based on 19 containers from two locations, limiting the extent to which the association can be generalised to other communities and container types. Sampling was also restricted to the dry season, from November to February, and may not adequately represent seasonal changes in breeding habitat availability and mosquito abundance. Finally, the absence of genetic analyses, experimental assessment of larval environmental conditions and pathogen screening limits interpretation of the morphometric findings and the epidemiological significance of the observed species distribution. In particular, mosquito occurrence alone cannot establish arbovirus circulation or transmission risk.

Despite these limitations, the findings have practical implications for *Aedes* surveillance and control in Ibadan and comparable environments. The greater larval abundance associated with discarded tyres supports prioritising their removal, proper disposal, recycling or appropriate storage within community-based source-reduction programmes. Such interventions should complement routine inspection and management of other water-holding containers. The differences between larval and ovitrap collections also support integrating both methods into routine surveillance to improve the assessment of species occurrence and breeding activity.

Future studies should extend sampling across wet and dry seasons and include larger, more evenly distributed samples of container habitats. Assessment of pupal productivity would provide additional information on the contribution of different container types to adult mosquito production. Further investigations should also examine the influence of vegetation, shade, container characteristics and larval environmental conditions on species distribution and development. Molecular characterisation and pathogen screening would help clarify population relationships and establish the epidemiological relevance of the observed species distribution. Integrating morphometric assessments with genetic analyses would further help distinguish environmentally induced variation from possible genetic differentiation.

Overall, this study provides useful baseline information on *Aedes* larval habitats, species occurrence and adult morphometric variation in Akinyele LGA. The findings reinforce the importance of discarded tyres as potential breeding habitats and demonstrate the value of complementary surveillance approaches. Further longitudinal and molecular investigations are needed to establish the broader ecological and epidemiological significance of these observations.

## CONCLUSION

This study showed that *Aedes aegypti* was the dominant species across the four study sites, although species composition varied between locations. Discarded tyres supported higher larval counts than plastic containers, while adult morphometric traits varied by species, sex and location. These findings highlight the importance of combining larval surveys with ovitrap monitoring and prioritising discarded tyre management in local *Aedes* control efforts. However, given the limited and uneven sampling, the findings should be interpreted as a local baseline rather than generalised to the wider area.

## DATA AVAILABILITY

The raw dataset and R-codes for analyses are available on https://figshare.com/projects/_p_dir_ltr_Codes_and_Dataset_for_Aedes_Paper_p_/286561.

## ACKNOWLEDGMENTS

The authors have no one to acknowledge.

## Author Contributions (CRediT)

**Conceptualization:** Kolade Ibrahim, Kehinde Popoola.

**Investigation:** Basirat Liadi-Azeez, Wasiu Ojifinni.

**Methodology**: Basirat Liadi-Azeez, Wasiu Ojifinni.

**Data curation:** Basirat Liadi-Azeez, Wasiu Ojifinni.

**Formal analysis:** Basirat Liadi-Azeez.

**Writing - original draft:** Basirat Liadi-Azeez.

**Supervision:** Kolade Ibrahim, Kehinde Popoola.

**Writing - review & editing:** Kolade Ibrahim, Kehinde Popoola.

